# The root-knot nematodes *Meloidogyne ethiopica, M. luci* and *M. inornata* have closely related and triploid genomes

**DOI:** 10.64898/2026.12.08.772269

**Authors:** Nik Susič, Georgios D. Koutsovoulos, Etienne G. J. Danchin, Saša Širca, Barbara Gerič Stare

**Affiliations:** Agricultural Institute of Slovenia, Plant Protection Department, Ljubljana, Slovenia; Biodiversity Computing Group, Institute of Computer Science, Foundation for Research and Technology Hellas, 100 Nikolaou Plastira, 70013 Heraklion, Crete, Greece; Institut Sophia Agrobiotech, INRAE, Université Côte d’Azur, Sophia-Antipolis, France

**Keywords:** Genomes, Genomics, Illumina, *Meloidogyne ethiopica* group, *Meloidogyne ethiopica*, *Meloidogyne inornata*, *Meloidogyne luci*, Root-knot nematodes

## Abstract

Root-knot nematodes from the genus *Meloidogyne* are polyphagous plant endoparasites and agricultural pests of global importance. We report the high-coverage genome sequencing, assembly and analysis of three *Meloidogyne* species, including *M. ethiopica* and *M. inornata* isolates from Chile, as well as five *M. luci* isolates from Guatemala, Iran, Türkiye and Slovenia. The resulting genome assemblies reached the lengths of 134.7-140.2 Mb for *M. luci*, 157.9 Mb for *M. inornata*, and 157.6 Mb for *M. ethiopica* genomes. Genome assemblies had the estimated gene space coverage of 91.5-95.6 % based on the Core Eukaryotic Genes Mapping Approach (CEGMA) score, and were 86.8-90.4 % complete according to Benchmarking Universal Single-Copy Orthologs (BUSCO) analysis. All sequenced genomes were found to be likely triploid, with two A and one B subgenomes (AAB). Principal component analysis based on SNPs showed close relationship between the three *Meloidogyne* species and species-specific clustering, as well as clustering influenced by geographical origins. The resulting genomic dataset constitutes a useful basis for comparative, population and functional genomics.

## Introduction

Root-knot nematodes (RKN) of the genus *Meloidogyne* (Nematoda, Tylenchida, Meloidogynidae) are among the most important plant parasites (Sasser 1977; Trudgill and Blok 2001; Bebber et al. 2014). RKN threaten crop production and cause significant economic damage, with annual losses estimated at 5 % of global agricultural production (Sasser and Carter 1985). The economic damage caused by plant-parasitic nematodes is estimated at EUR 110 billion per year worldwide (Danchin et al. 2013). The genus consists of approximately 100 nominal species, which are obligate parasites of almost all cultivated plants, including some of the most agriculturally important ones. Four main species are widespread globally and cause the most damage: *Meloidogyne incognita* (Kofoid and White, 1919) Chitwood, 1949, *M. arenaria* (Neal, 1889) Chitwood, 1949, *M. javanica* (Treub, 1885) Chitwood, 1949, and *M. hapla* Chitwood, 1949. RKN are plant endoparasites that cause the characteristic deformations of plant roots – root galls. This leads to general damage to host plants, due to limited uptake and transport of nutrients and water (Abad et al. 2003). On the basis of ribosomal DNA markers, three main phylogenetic clades have been defined within the RKN (Clades I, II and III) (De Ley et al. 2002). *M. arenaria, M. incognita* and *M. javanica* are RKN species belonging in the Clade I, sometimes also referred to as tropical RKN. They reproduce by parthenogenesis with dysfunctional meiosis (Blanc et al. 2025) and parasitize a wider range of host plant than the remaining species of this genus, which reproduce both by parthenogenesis with fully functional meiosis, and by amphimixis (Castagnone-Sereno and Danchin 2014; Mota and Danchin 2025). They are widespread in arable lands in tropical and subtropical regions worldwide, and have also spread to temperate regions (CABI, available at: http://www.cabi.org/isc).

The first step in an appropriate control program for RKN is the correct identification of the RKN species, since they have different yet overlapping host ranges, and different resistance genes in plants control different RKN species. A combination of several diagnostic methods is currently used for species identification: morphological analysis, host range determination, isoenzyme profiling and various molecular (DNA) markers. Within Clade I, species like *M. incognita, M. javanica*, and *M. arenaria* have been extensively studied at the genome level with multiple successive genome assemblies by different groups and covering various different populations (Mota and Danchin 2025). However, other important species like *M. luci* Carneiro et al., 2014 currently have only one reference genome so far (Susič et al. 2020) and closely related species like *M. ethiopica* Whitehead, 1968 and *M. inornata* Lordello, 1956 completely lack genomic resources. This prevents comparative genomics and population genomics analysis in these species. Identification of *M. ethiopica* specimens using classical morphology requires detailed analysis of the morphological characteristics of females, males and second-stage juveniles (J2). However, due to morphological similarity and intraspecific diversity within the group, specimens are very difficult to distinguish from the related nematode species *M. inornata* and the recently described species *M. luci* (Carneiro et al. 2014). These three closely related species, *M. ethiopica, M. inornata* and *M. luci*, form the nominal *M. ethiopica* group (MEG). MEG species differ in total numbers of chromosomes, however this may even vary significantly between populations of the same species: *M. ethiopica* (36-38 chromosomes, Randig et al. 2004; 40-46 chromosomes, Mandefro and Dagne 2000), *M. luci* (42-46 chromosomes, Carneiro et al. 2014) and *M. inornata* (54-58 chromosomes, Janssen et al. 2017). Analysis of the isoenzyme profiles of malate dehydrogenase (MDH) and esterase (Est) is a powerful yet complicated method for the identification of *Meloidogyne* species, especially tropical RKN (Clade I) species. With this method, isoenzymes of individual females are separated by size using polyacrylamide gel electrophoresis (Esbenshade and Triantaphyllou 1985, 1990). Several molecular markers can be used for phylogenetic studies of the order Tylenchida and the genus *Meloidogyne*. An example is the sequence of the small subunit (18S) ribosomal DNA (SSU-rDNA), which is a good phylogenetic marker for the phylum Nematoda and also a good marker for the family Tylenchidae. However, it is not informative for most species of the RKN Clade I (which includes MEG species), mainly due to the high intraspecific diversity and polyploidy (Holterman et al. 2006, 2009; Kiewnick et al. 2014, Gerič Stare et al., 2017). Despite the need for effective diagnostics, the correct identification of many species and populations of *Meloidogyne* spp. remains difficult. The reasons for this are close phylogenetic relationship of the species (Janssen et al. 2016), the polyploid hybrid origin and complex evolution of RKN Clade I species (Lunt et al. 2014; Szitenberg et al. 2017; Blanc-Mathieu et al. 2017; Dai et al. 2023; Mota et al. 2024), which accounts for the co-existence of highly variable rDNA regions in *M. luci*, and the related taxonomic ambiguities (Janssen et al. 2016; Gerič Stare et al. 2019). The exact taxonomic relationship between the MEG species is so far not clear (Gerič Stare et al. 2019). Regarding pest control methods, the most efficient and environmentally friendly strategy remains the deployment of nematode resistance genes in plants. However, only a few resistance genes are known to date and we know that some ‘virulent’ nematode populations can escape resistance. For instance, virulent populations that successfully infect *Mi-1* resistant tomato cultivars have been identified within the MEG group (Aydınlı and Mennan 2019, Susič et al. 2026).

The aim of this study was to determine the genome sequences of MEG species and populations and compare them. This resource represents a starting dataset to test open taxonomic questions; development of reliable species-specific molecular markers (e.g. DNA barcoding); as well as the study of the evolutionary adaptations of virulent populations at the genomic level to aid the development effective control strategies.

## Materials and Methods

### Nematode cultures

All the nematode cultures used for genome sequencing were maintained in a glasshouse of the Agricultural Institute of Slovenia as a part of the root-knot nematode collection. For selected species/isolates, single-female-derived lines were established by collecting egg-masses from individual females and rearing the resulting progeny separately (Table 1). Each line therefore represented the progeny derived from the eggs of a single female. This approach was used to reduce within-isolate variability among the nematodes intended for genome sequencing and avoid possible contamination by other RKN species.

**Table 1.** Species and isolates of root-knot nematodes (RKN) from the *Meloidogyne ethiopica* group, used for the genome sequencing, with their geographical origin.

| **RKN species** | **Isolate** | **Line** | **Geographical location (sourced from)** |
|---|---|---|---|
| *M. ethiopica* | CI-2A | V09 | Chile (a) |
| *M. inornata* | CI-F2642 | V07 | Chile (b) |
| *M. luci* | IR | V05 | Iran (b) |
| *M. luci* | TR1 | V06 | Türkiye (c) |
| *M. luci* | GVA-F0034 | V11 | Guatemala (b) |
| *M. luci* | Or-2 | V12 | Türkiye (c) |
| *M. luci* | SI-Smartno | V13 | Slovenia (d) |

<sup>(a)</sup> Dr. Pablo Meza D., Nematology Laboratory of INIA-La Platina, Santiago, Chile;
<sup>(b)</sup> Dr. Gerrit Karssen, Plant Protection Service, Wageningen, The Netherlands;
<sup>(c)</sup> Dr. Sevilhan Mennan, Department of Plant Protection, Faculty of Agriculture, Ondokuz Mayıs University, Samsun, Türkiye;
<sup>(d)</sup> Culture maintained at the Agricultural Institute of Slovenia. Reference genome sequenced previously (Susič et al. 2020), additional short-read data produced in this study.

RKN cultures were multiplied on susceptible tomato, devoid of resistance gene (*S. lycopersicum*) cultivar ‘Val’ (Semenarna Ljubljana, Slovenia), except for the virulent isolate *M. luci* ‘Or-2’ which was maintained on a *Mi1*.*2*-bearing resistant tomato hybrid ‘Venezia F1’ (Seminis / Bayer, USA). Tomato plants infected with RKN were grown in peat-less substrate to facilitate later egg cleaning. The substrate was composed of equal parts coarse-grained (MP-4) and fine-grained (MP-1/G) quartz sand (Termit, Slovenia) and was autoclaved before use. Sterile substrate was supplemented with 6 g/l of Osmocote® Exact Standard (ICL Specialty Fertilizers, Israel), N-P-K(+Mg) = 15-9-12(+2). The glasshouse maintained natural and supplemental artificial lighting in a 16-8 h day-night regime, and average temperature of 25 ± 3°C. Nematodes were allowed to complete one reproduction cycle (7-8 weeks) before harvesting. Nematode eggs were obtained from the root surface using sodium hypochlorite extraction method (Hussey and Barker 1973), excluding the use of blender to homogenise the roots. Instead, the roots were carefully cut into small 1 cm pieces before extraction to minimise the amount of plant debris. Extracted eggs were cleaned by sucrose flotation method (McClure et al. 1973) to eliminate plant material and small sand particles. Cleaned eggs were washed with deionised water (dH_2_O), pelleted by centrifugation and immediately frozen at -80°C until DNA extraction.

### Species identification via Isozyme analysis

The identity of RKN species / isolates was confirmed by determining isoenzyme profiles of Malate dehydrogenase (MDH; EC 1.1.1.37) and Esterase (Est; EC 3.1.1.1). Mature egg-laying females were isolated from RKN-infected tomato roots. Root galls were immersed in 0.9 % solution of NaCl (Merck, Germany) and females were carefully dissected from the root tissue using a scalpel and needle under a stereomicroscope Nikon SMZ-800 (Tokyo, Japan). Isolated females were placed on ice, washed with dH_2_O and transferred to a 12-sample well stamp in separate wells. Females of *M. javanica* were used as a control reference. 0.5 μl of extraction buffer was added to each female, which was then macerated with a needle. Samples were loaded on two 12/0.3 sample applicators and placed into the applicator arms of the PhastSystem™ electrophoresis (Pharmacia / GE Healthcare Bio-Sciences, Sweden). PhastGel® 8-25 % gradient gels with manufacturer-recommended buffer system were used for electrophoresis. The separation program and conditions were as described previously (Karssen et al. 1995). Following electrophoresis, the gels were stained for enzymatic activity in a Petri dish at 37°C with MDH staining solution for 5 min and Est staining solution for 30 min. The gels were washed with dH_2_O between each staining. The reaction was stopped by rinsing the gel with dH_2_O after isozyme phenotype patterns became clearly visible. Relative migration rates (Rm) of Est bands were calculated as the ratio of their migration distances to that of the slowest band of *M. javanica* reference phenotype, using the formula: Rm = d_(sample)_ / d_(reference)_. Value of d_(sample)_ is the migration distance of the respective Est band and d_(reference)_ is the migration distance of the slowest-migrating band of the *M. javanica* standard phenotype. This was used to confirm the correct identity of the RKN species. The composition of buffers and reagents used in isozyme analysis was described previously (Esbenshade and Triantaphyllou 1985). Briefly, the extraction buffer contained 20 % sucrose (Merck), 2 % Triton X-100 (Sigma-Aldrich, USA) and 0.01 % Bromophenol Blue (Sigma-Aldrich). MDH staining solution was prepared from 0.05 g β-NAD (Merck), 0.03 g nitro blue tetrazolium (Sigma-Aldrich), 0.02 g phenazine methosulphate (Sigma-Aldrich), 5.0 ml 0.5 M Tris (pH 7.1) (Sigma-Aldrich), and 7.5 ml of a sodium carbonate-malic acid solution (10.6 g Na_2_CO_3_ (Merck) and 1.34 g L-malic acid (TCI, Japan) in 100 ml dH_2_O), dissolved in 70 ml of dH_2_O. Est staining solution was mixed from 100 ml 0.1 M phosphate buffer (pH 7.3) (Merck), 0.06 g Fast Blue RR salt (Sigma-Aldrich), 0.03 g EDTA (Sigma-Aldrich) and 0.04 g 1-naphthyl acetate (Sigma-Aldrich) dissolved in 2 ml acetone (Merck).

### DNA extraction and sequencing

Nematode eggs were ground in liquid nitrogen and total genomic DNA (gDNA) was then obtained using phenol-chloroform extraction method. gDNA concentration was determined fluorometrically (Qubit; Thermo Fisher Scientific, USA) and 10 μg of gDNA of each sample was used for sequencing. Whole genome sequencing (WGS) was performed on the HiSeqX and Novaseq platforms (Illumina, USA) at Edinburgh Genomics (Edinburgh, Scotland, United Kingdom). All samples were sequenced on HiSeqX platform using 150 bp paired-end reads generated from 350 bp insert TruSeq DNA PCR-Free libraries (Illumina). Additionally, one sample from each of the three MEG species (V07, V09 and V13) were sequenced on NovaSeq platform using 250 bp paired-end reads generated from 550 bp insert libraries in order to achieve greater genome coverage and aid in genome assembly.

### Genome assembly and analysis

Before assembly, sequence reads for all samples were quality checked with FastQC v0.11.8 (Andrews 2018) and trimmed with the Trimmomatic v0.36 program (Bolger et al. 2014) using the Phred quality score cut-off at 20. Short-read data was used for various genome analyses using k-mers. Jellyfish v1.0 (Marçais and Kingsford 2011) was used for k-mer repertoire and counting (k = 21) and read coverage for genome copy number assessment. K-mer statistics were then used in Smudgeplot v0.1.3 and GenomeScope v2.0 (Ranallo-Benavidez et al. 2020) to estimate genome ploidy, heterozygosity, repeat content and sizes, using a triploid genome model (as determined by Smudgeplot). KAT v2.4.1 (Mapleson et al. 2017) was used to assess the co-occurrence, coverage and frequencies of k-mers in the sequence reads vs. the *de novo* genome assemblies.

SPAdes v3.11.1 assembler (Bankevich et al. 2012) was used to generate preliminary *de novo* genome assemblies using k-mer sizes of 21, 33, 55, 77, 99 and 127. Preliminary assemblies were then analysed with Blobtools (Laetsch and Blaxter 2017) to check for the presence of contaminant DNA sequences. Platanus-allee v2.2.2 assembler (Kajitani et al. 2019) with consensus-scaffolding module was used to achieve the final MEG genome assemblies from Illumina reads produced in this study. It was chosen as it enables better assembly resolution of divergent heterozygous sequences. To qualitatively assess the completeness of the resulting genome assemblies, Core Eukaryotic Genes Mapping Approach (CEGMA) v2.5 (Parra et al. 2007), and Benchmarking Universal Single-Copy Orthologs (BUSCO) v3.1.0 (dataset: eukaryota, version: odb9) (Simão et al. 2015) analyses were performed.

Differences between selected RKN species / isolates were determined by mapping reads on the reference genome of *M. luci* ‘SI-Smartno’ V13 (Susič et al. 2020) and determining single nucleotide variants (SNVs). The BWA program (Li and Durbin 2009) was used for mapping, and mapped sequences were then sorted, duplicates removed and indexed using SAMtools (Li et al. 2009). The FreeBayes program (Garrison and Marth 2012) was used in diploid mode to determine SNVs, which were filtered using the ‘vcffilter’ program from the VCFlib toolkit (Garrison et al. 2022) with parameters QUAL>20 (Phred quality value) and DP>100 (level of sequence coverage). Principal component analysis (PCA) method implemented in R (R Core Team 2018), package ‘SNPRelate’ v1.22.0 (Zheng et al. 2012) was used to cluster the selected RKN species / isolates according to their similarities and differences in terms of SNV patterns.

## Results

Identities of the *Meloidogyne* species used for genome sequencing were confirmed with MDH and Est isoenzyme profiles. MDH staining (purple bands) showed N1 phenotype (single band) in all samples, typical for Clade I *Meloidogyne* species, including *M. javanica* standard used as control. Est staining (black bands) revealed the expected three-banded patterns in all tested samples (Figure 1). Position of Est bands varied slightly between different MEG species. Recorded Rm rates of Est bands were 1.0, 1.1 and 1.2 for *M. javanica* (J3 phenotype); 0.99, 1.07 and 1.2 for *M. ethiopica* (E3); 0.96, 1.06 and 1.19 for *M. inornata* (I3=Y3); and 1.0, 1.05, 1.16 for *M. luci* (L3).

**Figure 1.**
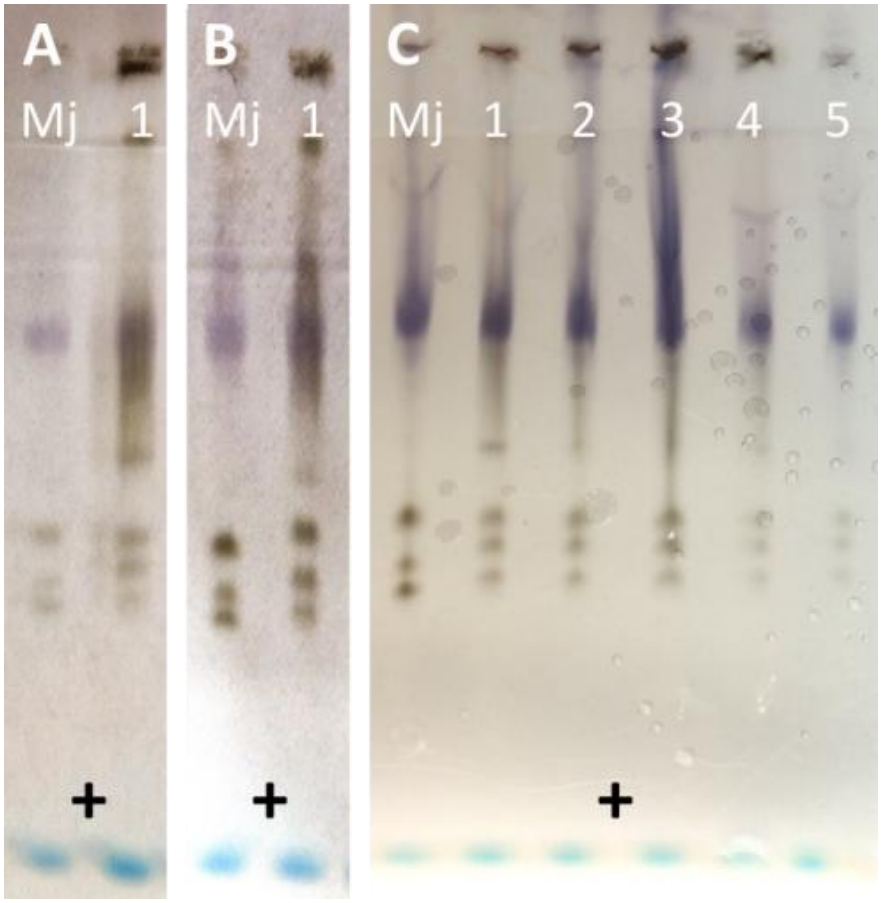
Malate dehydrogenase (MDH, purple bands) and esterase (Est, black bands) isozyme profiles confirmed the identity of *Meloidogyne* isolates used for genome sequencing, compared to *M. javanica* standard profile N1J3 (Mj). A) *M. ethiopica* line V09 with isozyme profile N1E3 (lane 1); B) *M. inornata* line V07 with profile N1I3(I3=Y3) (lane 1); C) Characteristic N1L3 profiles of *M. luci* lines V05 (lane 1), V06 (lane 2), V11 (lane 3), V12 (lane 4), and V13 (lane 5).

All seven MEG lines were successfully sequenced using short-read NGS platforms (Illumina HiSeqX and Novaseq). At least 40-fold and 300-fold genome coverage was achieved using HiSeqX and Novaseq short-read data, respectively (Table 2). Sequencing data was deposited in the NCBI GenBank under BioProject accession: PRJNA1501288 (Additional information listed in Supplementary Table 1). Blobtools analysis of preliminary genome assemblies showed that only ≤ 2 % of contigs / scaffolds mapped to possible contaminant DNA (mapped to phyla other than Nematoda: Arthropoda, Chordata, Streptophyta, Proteobacteria, Ascomycota, and others), but displayed similar GC% and coverage distributions to the main data (Table 3). Read datasets were thus not cleaned further for final assemblies. Using short-read data, Platanus-allee produced final assemblies that reached the lengths of 134.7-140.2 Mb for *M. luci*, 157.9 Mb for *M. inornata*, and 157.6 Mb for *M. ethiopica* genomes. Utilising longer Novaseq reads (250 bp) substantially improved assembly statistics (Table 2). Final assemblies were analysed for gene set completeness using CEGMA and BUSCO pipelines. Assemblies had the estimated gene space coverage of 91.5-95.6 % with an average 2.3-2.4 copies of CEGs based on CEGMA, and were 86.8-90.4 % complete based on the BUSCO eukaryote set (n = 303). Short-read assemblies averaged 39.6-59.1 % of duplicated BUSCO genes, and V13 reference contained 66 %. According to Smudgeplot analyses, all seven MEG isolates were estimated to have triploid AAB genomes with two A and one B subgenome (Supplementary Figure 1). GenomeScope analysis, using a ploidy parameter of 3n (triploid) yielded estimated total triploid genome sizes of *M. luci* ranging 223-233 Mb, *M. inornata* 232 Mb and *M. ethiopica* around 237 Mb in size (Supplementary Table 2). Estimates for genome size were 1.5-1.7 times larger than the generated genome assemblies (except for the previously published reference assembly of *M. luci* ‘SI-Smartno’ V13), suggesting some highly homozygous AA genome regions were partially collapsed during assembly process. KAT analysis showed additional indications of collapsed homozygous content in all assemblies. Indeed, a dark minor peak, indicating kmers missing in the assembly, at the same coverage as the genome heterozygous peak was consistently observed (Supplementary Figure 2). This trend was less marked in the V13 reference genome, indicating that long reads allow better unzipping highly-similar subgenomes.

**Table 2.**
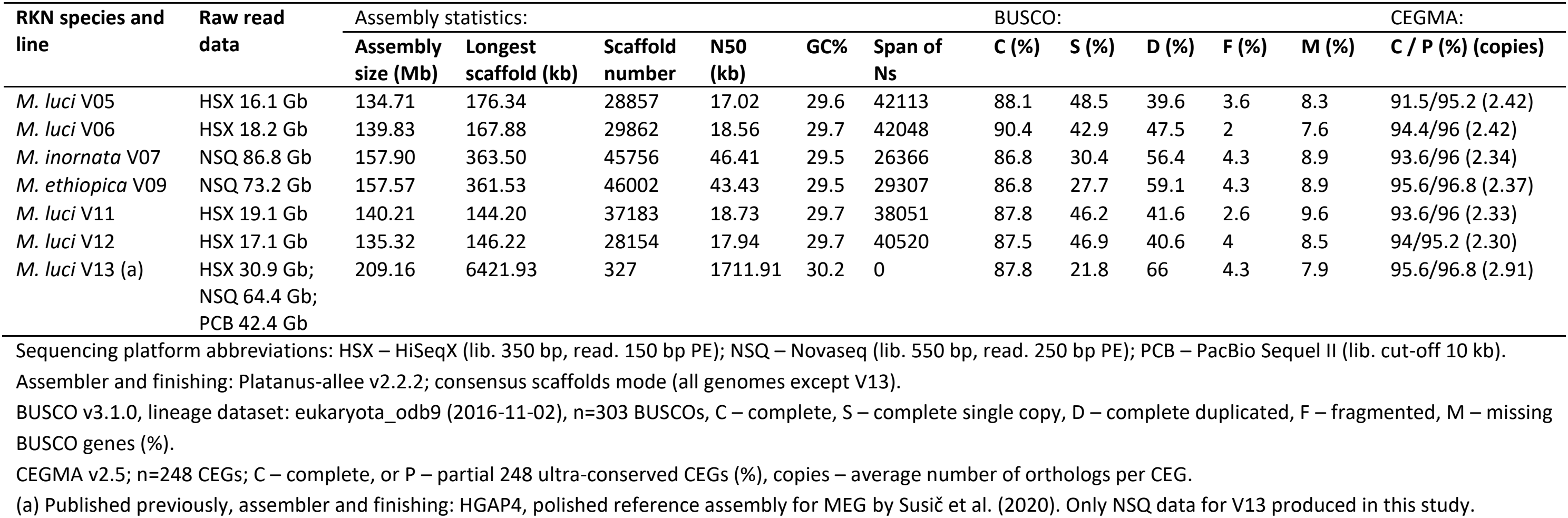
Genome assembly statistics and completeness based on Benchmarking Universal Single-Copy Orthologs (BUSCO) and Core Eukaryotic Genes Mapping Approach (CEGMA) analyses.

**Table 3.**
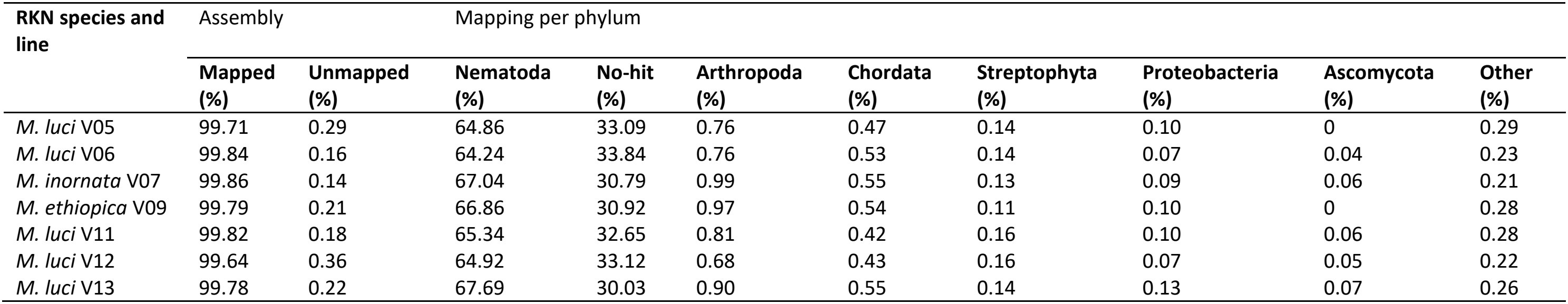
Blobtools contaminant analysis of preliminary MEG isolate assemblies.

| **RKN species and line** | Assembly |  | Mapping per phylum |  |  |  |  |  |  |  |
|  | **Mapped (%)** | **Unmapped (%)** | **Nematoda (%)** | **No-hit (%)** | **Arthropoda (%)** | **Chordata (%)** | **Streptophyta (%)** | **Proteobacteria (%)** | **Ascomycota (%)** | **Other (%)** |
|---|---|---|---|---|---|---|---|---|---|---|
| *M. luci* V05 | 99.71 | 0.29 | 64.86 | 33.09 | 0.76 | 0.47 | 0.14 | 0.10 | 0 | 0.29 |
| *M. luci* V06 | 99.84 | 0.16 | 64.24 | 33.84 | 0.76 | 0.53 | 0.14 | 0.07 | 0.04 | 0.23 |
| *M. inornata* V07 | 99.86 | 0.14 | 67.04 | 30.79 | 0.99 | 0.55 | 0.13 | 0.09 | 0.06 | 0.21 |
| *M. ethiopica* V09 | 99.79 | 0.21 | 66.86 | 30.92 | 0.97 | 0.54 | 0.11 | 0.10 | 0 | 0.28 |
| *M. luci* V11 | 99.82 | 0.18 | 65.34 | 32.65 | 0.81 | 0.42 | 0.16 | 0.10 | 0.06 | 0.28 |
| *M. luci* V12 | 99.64 | 0.36 | 64.92 | 33.12 | 0.68 | 0.43 | 0.16 | 0.07 | 0.05 | 0.22 |
| *M. luci* V13 | 99.78 | 0.22 | 67.69 | 30.03 | 0.90 | 0.55 | 0.14 | 0.13 | 0.07 | 0.26 |

PCA analysis of identified single nucleotide variants (SNV) in the assembled genomes of seven MEG isolates showed that the analysed MEG genomes segregated into three clusters in the PCA space. First two principal components (PC1 + PC2) described most of the variation at 84.5 % (Figure 2). Most *M. luci* lines clustered together (V05, V06, V12 and V13), except for V11 separated mostly along the second PC, which represents a geographically distinct *M. luci* ‘GVA-F0034’ isolate from Guatemala. *M. inornata* (V07) and *M. ethiopica* (V09) clustered together and also represented a separate group from *M. luci*.

**Figure 2.**
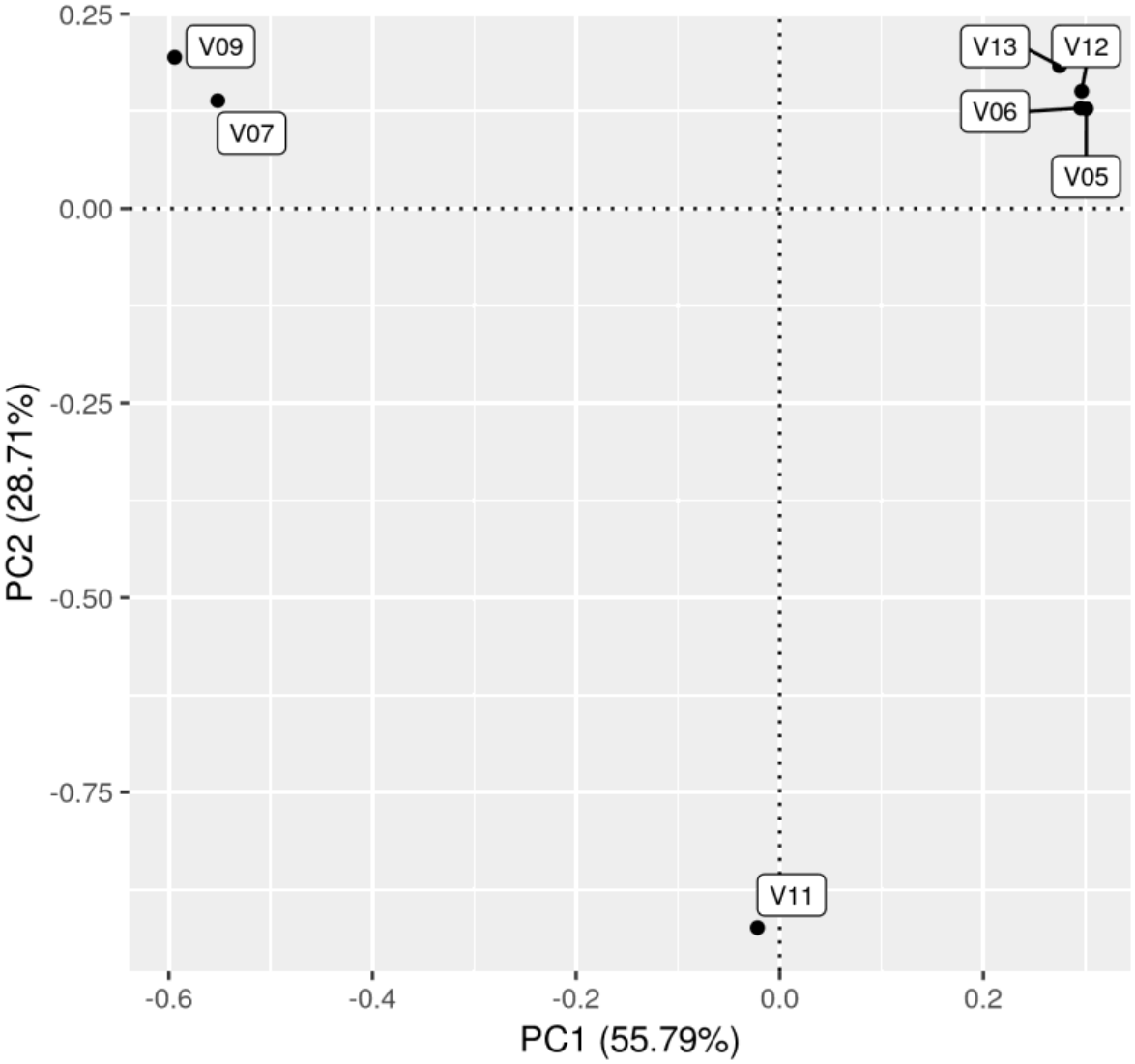
Principal component analysis (PCA) results of differences between selected species / isolates of RKN from the group *Meloidogyne ethiopica* (MEG) based on single nucleotide variants (SNV). Analysis included *M. luci* isolates (lines) ‘IR’ (V05), ‘TR1’ (V06), ‘GVA-F0034’ (V11), ‘Or-2’ (V12) and ‘SI-Smartno’ (V13); *M. ethiopica* ‘CI-2A’ (V09); and *M. inornata* ‘CI-F2642’ (V07).

## Discussion

Several genomes of tropical RKN species of *Meloidogyne* spp. from Clade I have already been sequenced (Abad et al. 2008; Lunt et al. 2014; Blanc-Mathieu et al. 2017; Szitenberg et al. 2017; Koutsovoulos et al. 2020; Susič et al. 2020, Poullet et al. 2025; Dai et al. 2023; Mota et al. 2024; Mota and Danchin 2025), and such genomic projects have shown that these RKN Clade I species are complex allopolyploids. They are indeed made of quite diverged A and B subgenomes, with, most species being either AAB hypotriploids or AABB tetraploids and numerous transposable elements (Blanc-Mathieu et al. 2017; Szitenberg et al. 2017; Mota et al. 2024). This also appears to be true for the MEG species sequenced in this study. K-mer analyses using Smudgeplot and GenomeScope indicated that all of the analysed MEG genomes are triploid (AAB) with a relatively high divergence (ca. 6.5% average ‘heterozygosity’), consistent with the previous long-read version of the *M. luci* genome (Susic et al. 2020) and *M. incognita* genomes (Dai et al. 2023; Mota et al. 2024). Triploid genome model could also be inferred from the CEGMA and BUSCO results. Indeed, the average number of gene copies per CEG at 2.3-2.4 supports the triploid genome model, and 40-60 % of BUSCO genes are duplicated. It is important to note that this trend is even more apparent when comparing MEG genome assemblies produced in this study to the *M. luci* ‘SI-Smartno’ V13 reference assembly produced previously using long reads (Susič et al. 2020). V13 contained an average number of CEGs at 2.9 and much higher proportion of duplicated BUSCO genes (around 66 %) than the other six genomes assembled using short-sequence reads. Even when using slightly longer sequence reads (250 bp, Novaseq) for the genomes V07 and V09, instead of 150 bp (HiSeqX) for V05, V06, V11 and V12, significant improvements in final assembly length, scaffold length and N50 were achieved (Table 2). Considering the complexity of MEG species genomes, long-read sequencing platforms and chromosome conformation capture approaches (e.g. Hi-C) should be utilised for future WGS efforts. As such, reference V13 assembly is probably closer to the biological reality considering the final genome size (209.2 Mb) and GenomeScope k-mer based estimations (220-230 Mb), compared to MEG assemblies reported in this study. By analysing genome sequences of the triploid nematodes *M. enterolobii* Yang and Eisenback, 1983, *M. floridensis* Handoo et al., 2004, *M. incognita* (probable triploids), as well as those of *M. arenaria* and *M. javanica* (probable tetraploids), Ranallo-Benavidez et al. (2020) estimated that the actual genome sizes are 1.7-2.7 times larger than short-read based genome assemblies available in public databases by that time, due to partially collapsed sequences of highly homologous subgenomes regions in the assembled genome sequences. Using long-read data for *M. incognita, M. javanica* and *M. arenaria* more recently yielded genome assemblies that were now consistent with genome sizes estimated with k-mers (Dai et al. 2023; Mota et al. 2024). This illustrates the ability of long-read data to unzip the genome regions that have been collapsed by using only short reads. Assessment of short-read MEG assemblies using KAT provided further indices for this. Compared to V13 reference, short-read assemblies (V05-V12) were shorter and more collapsed. Indeed, we observe a higher dark peak of missing k-mers at the multiplicity / coverage of the heterozygous content (k-mers present 1 time in the assembly) in short read assemblies as compared to the long read assembly. Similarly, under the peak representing regions present two times in the assembly (2×) we systematically observe a substantial red peak, indicating k-mers present only 1 time in the assembly at the multiplicity expected for those present 2 times. This red peak is much reduced in the long read assembly of V13 (Supplementary Figure 2).

It has previously been shown that the three MEG species *M. ethiopica, M. inornata* and *M. luci* were closely related (Gerič Stare et al. 2019). Indeed, European *M. luci* isolates were previously misidentified as *M. ethiopica* due to the high similarity between MEG species. Specifically, it was shown that these three species form a monophyletic group in which *M. luci* formed a subclade while *M. ethiopica* and *M. inornata* could not be distinguished (Gerič Stare et al. 2017). The correct phylogenetic placement of different isolates of MEG species within *Meloidogyne* Clade I thus remain difficult to discern. This observation was confirmed by PCA analysis of identified SNVs in the genome assemblies of the seven isolates from the MEG group (Figure 2). *M. luci* isolates together formed a cluster including isolates ‘IR’ (V05), ‘TR1’ (V06), ‘Or-2’ (V12) and ‘SI-Smartno’ (V13). *M. luci* cluster was separate from *M. ethiopica* ‘CI-2A’ (V09) and *M. inornata* ‘CI-F2642’ (V07) which were clustered together. Additionally, *M. luci* isolate ‘GVA-F0034’ (V11) from Guatemala was separated from the rest of the *M. luci* cluster. PCA results complement previous analysis by Janssen et al. (2016) who showed that *M. luci* from Slovenia and Iran shared the same haplotype, while *M. luci* from Guatemala exhibited a different haplotype in a paraphyletic position. Furthermore, phylogenetic reconstruction of the entire *Meloidogyne* genus, based on available and newly assembled mitochondrial genomes supported the findings described herein. Mitogenome-based RKN phylogeny grouped *M. luci* isolates from Iran, Türkiye and Slovenia together, while *M. luci* from Guatemala branched closer to *M. ethiopica* V09 and *M. inornata* V07 isolates from Chile (El-Khatib et al. 2026 *Manuscript in preparation*). To further explore these observations, complete genomes (including mitochondrial genomes) of several more *M. ethiopica* and *M. inornata* isolates will have to be obtained in the future. Interestingly, isoenzyme analyses for identity confirmation of the sequenced isolates/lines did not show any apparent differences in MDH and Est profiles between different *M. luci* isolates/lines. Measured relative mobility (Rm) rates differed slightly between samples. However, such differences regularly occur between different types of electrophoretic gels, separation runtimes and even condition of samples (Širca et al. 2021).

Among the seven sequenced MEG lines represented, virulence / avirulence status, relative to the *Mi-1* resistance gene was known for only one isolate: *M. luci* ‘Or-2’ (V12), which was virulent (not controlled by the resistance). Therefore the available data did not allow us to draw any conclusions about the possible genetic mechanisms underlying virulence at this stage. Isolate V12 did not significantly stand out in PCA analysis. In order to determine the genetic variations underlying virulence, and possible virulence markers, more virulent and avirulent isolates should be compared on a genomic level, using high-quality genome assemblies in the future.

## Data availability

Raw genome sequencing reads for the seven nematode isolates used in this study have been deposited in the NCBI GenBank Sequence Read Archive (SRA) under BioProject: PRJNA1501288.

## Acknowledgments

The sequencing was performed at Edinburgh Genomics in 2019. This research was partially funded by Slovenian Research and Innovation Agency (ARIS Grants No. MR 38128, P4–0072, P4–0431, 08-130-9/2023 Developmental Funding Pillar of Agricultural Institute of Slovenia) and European Union under the Horizon Europe programme (Grant Agreement No. 101083727, NEM-EMERGE). The research was done using the Research infrastructure ELIXIR-SI (https://elixir-slovenia.org), funded by the European Regional Development Fund, the Ministry of Science, Education and Sports and by ARIS. The authors would like to thank Dr. Pablo Meza D. (Nematology Laboratory of INIA-La Platina, Santiago, Chile), Dr. Gerrit Karssen (Plant Protection Service, Wageningen, The Netherlands) and Dr. Sevilhan Mennan (Department of Plant Protection, Faculty of Agriculture, Ondokuz Mayıs University, Samsun, Türkiye) for providing live nematode cultures that were included in the root-knot nematode collection of the Agricultural Institute of Slovenia.

## Notes

### Competing Interest Statement

The authors have declared no competing interest.

## References

Abad P et al. 2008. Genome sequence of the metazoan plant-parasitic nematode Meloidogyne incognita. Nat Biotechnol. 26(8):909–915. 10.1038/nbt.1482

Andrews S. 2018. FastQC - A Quality Control tool for High Throughput Sequence Data. [accessed 2019 Mar 7]. https://www.bioinformatics.babraham.ac.uk/projects/fastqc/

Aydınlı G, Mennan S. 2019. Reproduction of root-knot nematode isolates from the middle Black Sea Region of Turkey on tomato with Mi-1.2 resistance gene. Türk Entomol Derg. 417–427. 10.16970/entoted.582406

Bankevich A et al. 2012. SPAdes: A New Genome Assembly Algorithm and Its Applications to Single-Cell Sequencing. J Comput Biol. 19(5):455–477. 10.1089/cmb.2012.0021

Bebber DP, Holmes T, Gurr SJ. 2014. The global spread of crop pests and pathogens. Glob Ecol Biogeogr. 23(12):1398–1407. 10.1111/geb.12214

Blanc CS, Delattre M, Van Doninck K. 2025. Cracking the meiotic secrets behind animals asexuality: when cytology seduces genomics to decode asexual meiosis. J Evol Biol. 38(7):832–850. 10.1093/jeb/voaf045

Blanc-Mathieu R et al. 2017. Hybridization and polyploidy enable genomic plasticity without sex in the most devastating plant-parasitic nematodes. PLoS genet. 13(6):e1006777. 10.1371/journal.pgen.1006777

Bolger AM, Lohse M, Usadel B. 2014. Trimmomatic: a flexible trimmer for Illumina sequence data. Bioinformatics. 30(15):2114–2120. 10.1093/bioinformatics/btu170

Carneiro RMDG et al. 2014. Meloidogyne luci n. sp. (Nematoda: Meloidogynidae), a root-knot nematode parasitising different crops in Brazil, Chile and Iran. Nematology. 16(3):289–301. 10.1163/15685411-00002765

Carter CC, Sasser JN, editors. 1985. Overview of the international Meloidogyne project 1975-1984. In: An Advanced Treatise on Meloidogyne, Volume I: Biology and Control. Department of Plant Pathology, North Carolina State University and the United States Agency for International Development; p 19–24

Castagnone-Sereno P, Danchin EGJ. 2014. Parasitic success without sex - the nematode experience. J Evolution Biol. 27(7):1323–1333. 10.1111/jeb.12337

Dai D et al. 2023. Unzipped chromosome-level genomes reveal allopolyploid nematode origin pattern as unreduced gamete hybridization. Nat Commun. 14(1):7156. 10.1038/s41467-023-42700-w

Danchin EGJ et al. 2013. Identification of Novel Target Genes for Safer and More Specific Control of Root-Knot Nematodes from a Pan-Genome Mining Ghedin E, editor. PLoS Pathog. 9(10):e1003745. 10.1371/journal.ppat.1003745

De Ley IT et al. 2002. Phylogenetic Analyses of Meloidogyne Small Subunit rDNA. J Nematol. 34(4):319–327

El-Khatib M et al. 2026. Meloidogyne Mitochondrial Phylogeny: Establishing a New Species Identification Strategy for Root-Knot Nematodes. Manuscript in preparation

Esbenshade PR, Triantaphyllou AC. 1985. Use of Enzyme Phenotypes for Identification of Meloidogyne Species. J Nematol. 17(1):6–20

Esbenshade PR, Triantaphyllou AC. 1990. Isozyme Phenotypes for the Identification of Meloidogyne Species. J Nematol. 22(1):10–15

Garrison E et al. 2022. A spectrum of free software tools for processing the VCF variant call format: vcflib, bio-vcf, cyvcf2, hts-nim and slivar. PLoS Comput Biol. 18(5):e1009123. 10.1371/journal.pcbi.1009123

Garrison E, Marth G. 2012. Haplotype-based variant detection from short-read sequencing. arXiv:12073907 [q-bio]. 1–9

Gerič Stare B et al. 2017. Reported populations of Meloidogyne ethiopica in Europe identified as Meloidogyne luci. Plant Dis. 101(9):1627–1632. 10.1094/PDIS-02-17-0220-RE

Gerič Stare B et al. 2019. Recognition of species belonging to Meloidogyne ethiopica group and development of a diagnostic method for its detection. Eur J Plant Pathol. 154(3):621–633. 10.1007/s10658-019-01686-2

Holterman M et al. 2006. Phylum-Wide Analysis of SSU rDNA Reveals Deep Phylogenetic Relationships among Nematodes and Accelerated Evolution toward Crown Clades. Mol Biol Evol. 23(9):1792–1800. 10.1093/molbev/msl044

Holterman M et al. 2009. Small Subunit rDNA-Based Phylogeny of the Tylenchida Sheds Light on Relationships Among Some High-Impact Plant-Parasitic Nematodes and the Evolution of Plant Feeding. Phytopathology. 99(3):227–235. 10.1094/PHYTO-99-3-0227

Hussey RS, Barker KR. 1973. Comparison of methods of collecting inocula for Meloidogyne spp., including a new technique. Plant Dis Reptr. 57(12):1025–1028

Janssen T et al. 2016. Mitochondrial coding genome analysis of tropical root-knot nematodes (Meloidogyne) supports haplotype based diagnostics and reveals evidence of recent reticulate evolution. Sci Rep. 6(1):22591. 10.1038/srep22591

Janssen T et al. 2017. Integrative taxonomy of root-knot nematodes reveals multiple independent origins of mitotic parthenogenesis. PLOS ONE. 12(3):e0172190. 10.1371/journal.pone.0172190

Kajitani R et al. 2019. Platanus-allee is a de novo haplotype assembler enabling a comprehensive access to divergent heterozygous regions. Nature Communications. 10(1):1–15. 10.1038/s41467-019-09575-2

Karssen G, Van Hoenselaar T, Verkerk-Bakker B, Janssen R. 1995. Species identification of cyst and root-knot nematodes from potato by electrophoresis of individual females. Electrophoresis. 16(1):105–109. 10.1002/elps.1150160119

Kiewnick S et al. 2014. Comparison of two short DNA barcoding loci (COI and COII) and two longer ribosomal DNA genes (SSU & LSU rRNA) for specimen identification among quarantine root-knot nematodes (Meloidogyne spp.) and their close relatives. Eur J Plant Pathol. 140(1):97–110. 10.1007/s10658-014-0446-1

Koutsovoulos GD et al. 2020. Genome assembly and annotation of Meloidogyne enterolobii, an emerging parthenogenetic root-knot nematode. Sci Data. 7(1):324. 10.1038/s41597-020-00666-0

Laetsch DR, Blaxter ML. 2017. BlobTools: Interrogation of genome assemblies. F1000Res. 6:1287. 10.12688/f1000research.12232.1

Li H et al. 2009. The Sequence Alignment/Map format and SAMtools. Bioinformatics. 25(16):2078–2079. 10.1093/bioinformatics/btp352

Li H, Durbin R. 2009. Fast and accurate short read alignment with Burrows–Wheeler transform. Bioinformatics. 25(14):1754–1760. 10.1093/bioinformatics/btp324

Lunt DH, Kumar S, Koutsovoulos G, Blaxter ML. 2014. The complex hybrid origins of the root knot nematodes revealed through comparative genomics. PeerJ. 2:e356. 10.7717/peerj.356

Mandefro W, Dagne K. 2000. Cytogenetic and esterase isozyme variation of root-knot nematode populations from Ethiopia. Afr J Plant Prot. 10:39–47

Mapleson D et al. 2017. KAT: a K-mer analysis toolkit to quality control NGS datasets and genome assemblies Berger B, editor. Bioinformatics. 33(4):574–576. 10.1093/bioinformatics/btw663

Marçais G, Kingsford C. 2011. A fast, lock-free approach for efficient parallel counting of occurrences of k-mers. Bioinformatics. 27(6):764–770. 10.1093/bioinformatics/btr011

McClure MA, Kruk TH, Misaghi I. 1973. A method for obtaining quantities of clean Meloidogyne eggs. J Nematol. 5(3):230

Mota APZ et al. 2024. Unzipped genome assemblies of polyploid root-knot nematodes reveal unusual and clade-specific telomeric repeats. Nat Commun. 15(1):773. 10.1038/s41467-024-44914-y

Mota APZ, Danchin EG. 2025. Genomic characteristics of root-knot nematodes: a major group of crop pests. EcoEvoRxiv. 1–16. 10.32942/X2Z06K

Parra G, Bradnam K, Korf I. 2007. CEGMA: a pipeline to accurately annotate core genes in eukaryotic genomes. Bioinformatics. 23(9):1061–1067. 10.1093/bioinformatics/btm071

Poullet M et al. 2025. High-fidelity annotated triploid genome of the quarantine root-knot nematode, Meloidogyne enterolobii. Sci Data. 12(1):184. 10.1038/s41597-025-04434-w

R Core Team. 2018. R: A Language and Environment for Statistical Computing. https://www.R-project.org/

Ranallo-Benavidez TR, Jaron KS, Schatz MC. 2020. GenomeScope 2.0 and Smudgeplot for reference-free profiling of polyploid genomes. Nat Commun. 11(1):1432. 10.1038/s41467-020-14998-3

Randig O, Almeida MR, Gomes AC, Carneiro R. 2004. Additional information on Meloidogyne ethiopica Whitehead, 1968 (Tylenchida: Meloidogynidae), a root-knot nematode parasitising kiwi fruit and grape-vine from Brazil and Chile. Nematology. 6(1):109–123. 10.1163/156854104323072982

Sasser JN. 1977. Worldwide dissemination and importance of the root-knot nematodes, Meloidogyne spp. J Nematol. 9(1):26–29

Simão FA et al. 2015. BUSCO: assessing genome assembly and annotation completeness with single-copy orthologs. Bioinformatics. 31(19):3210–3212. 10.1093/bioinformatics/btv351

Susič N et al. 2020. Genome sequence of the root-knot nematode Meloidogyne luci. J Nematol. 52:e2020–25. 10.21307/jofnem-2020-025

Susič N et al. 2026. Virulence of Slovenian root-knot nematodes (Meloidogyne spp.) populations against Mi-resistant tomato. In S. Trdan (Ed.), 17th Slovenian Conference on Plant Protection with International Participation, Plant Protection Society of Slovenia, 136–137.

Szitenberg A et al. 2017. Comparative Genomics of Apomictic Root-Knot Nematodes: Hybridization, Ploidy, and Dynamic Genome Change. Genome Biol Evol. 9(10):2844–2861. 10.1093/gbe/evx201

Širca S et al. 2021. Report of the Euphresco project 2016-A-199: Global warming and distribution of root-knot nematode species of the tropical group (MeloTrop). Zenodo p 39. [accessed 2026 Mar 31]. https://zenodo.org/records/5171594. 10.5281/zenodo.5171594

Trudgill DL, Blok VC. 2001. Apomictic, polyphagous root-knot nematodes: exceptionally successful and damaging biotrophic root pathogens. Annu Rev Phytopathol. 39:53–77. 10.1146/annurev.phyto.39.1.53

Zheng X et al. 2012. A high-performance computing toolset for relatedness and principal component analysis of SNP data. Bioinformatics. 28(24):3326–3328. 10.1093/bioinformatics/bts606

