## Supplementary Data for "The root-knot nematodes *Meloidogyne ethiopica, M. luci* and *M. inornata* have closely related and triploid genomes"

**Supplementary Table 1.** Genome sequencing short-read data and assemblies produced in this study, with NCBI GenBank accession numbers.

| RKN species and line | BioSample accession | SRA accession |
| --- | --- | --- |
| *M. luci* V05 | SAMN61903262 | SRR39804775 |
| *M. luci* V06 | SAMN61903263 | SRR39804774 |
| *M. inornata* V07 | SAMN61903264 | SRR39804773 |
| *M. ethiopica* V09 | SAMN61903265 | SRR39804772 |
| *M. luci* V11 | SAMN61903266 | SRR39804771 |
| *M. luci* V12 | SAMN61903267 | SRR39804770 |
| *M. luci* V13 | SAMN61903268 | SRR39804769 |

**Supplementary Table 2.** GenomeScope profile summaries of the sequenced genomes.

| Genome | *M. luci* V05 | *M. luci* V06 | *M. inornata* V07 | *M. ethiopica* V09 | *M. luci* V11 | *M. luci* V12 | *M. luci* V13 (a) |
| --- | --- | --- | --- | --- | --- | --- | --- |
| **Homozygous (aaa) (%)** | 93.8 | 93.7 | 93.7 | 93.7 | 93.6 | 93.6 | 93.9 |
| **Heterozygous (not aaa) (%)** | 6.4 | 6.4 | 6.5 | 6.4 | 6.5 | 6.5 | 6.2 |
| **Heterozygous (aab) (%)** | 5.6 | 5.7 | 5.8 | 5.7 | 5.8 | 5.7 | 5.5 |
| **Heterozygous (abc) (%)** | 0.8 | 0.7 | 0.7 | 0.7 | 0.7 | 0.8 | 0.7 |
| **Genome haploid length (Mbp)** | 76.2 | 77.8 | 77.2 | 79.0 | 75.7 | 74.5 | 77.7 |
| **Genome repeat length (Mbp)** | 27.9 | 28.8 | 28.7 | 30.6 | 27.2 | 27.0 | 30.0 |
| **Genome unique length (Mbp)** | 48.3 | 48.9 | 48.6 | 48.4 | 48.5 | 47.6 | 47.6 |
| **3-ploid model fit (%)** | 94.2 | 94.5 | 89.2 | 88.5 | 94.2 | 94.4 | 87.6 |
| **Read error rate (%)** | 0.1 | <0.1 | <0.1 | <0.1 | <0.1 | <0.1 | <0.1 |

(a) Short-read data produced in this study was used for GenomeScope analysis.

**Supplementary Figure 1.** Smudgeplot analysis inferring genome ploidies of the sequenced *M. luci* isolates (lines) 'IR' (V05), 'TR1' (V06), 'GVA-F0034' (V11) and 'Or-2' (V12); *M. ethiopica* 'CI-2A' (V09); and *M. inornata* 'CI-F2642' (V07). *M. luci* 'SI-Smartno' (V13) genome has been analysed previously (Susič et al. 2020).

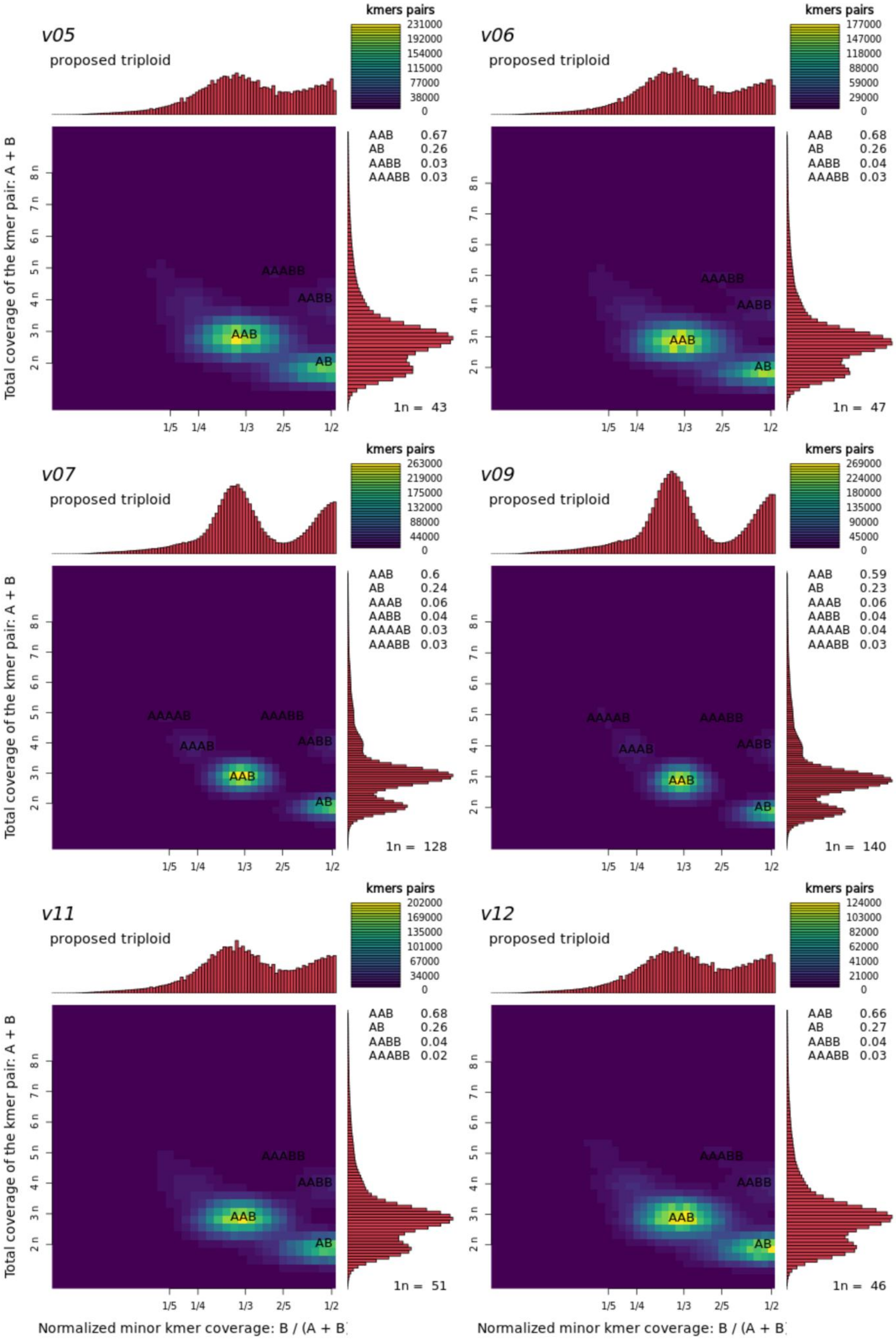

**Supplementary Figure 2.** KAT analysis of read k-mer frequency versus assembly copy number stacked histograms for genome assemblies of A) *M. luci* 'IR' (V05), B) 'TR1' (V06), C) *M. inornata* 'CI-F2642' (V07), D) *M. ethiopica* 'CI-2A' (V09), E) *M. luci* 'GVA-F0034' (V11) and F) 'Or-2' (V12) produced in this study. G) Analysis of previously published *M. luci* 'SI-Smartno' (V13) reference genome (Susič et al. 2020).

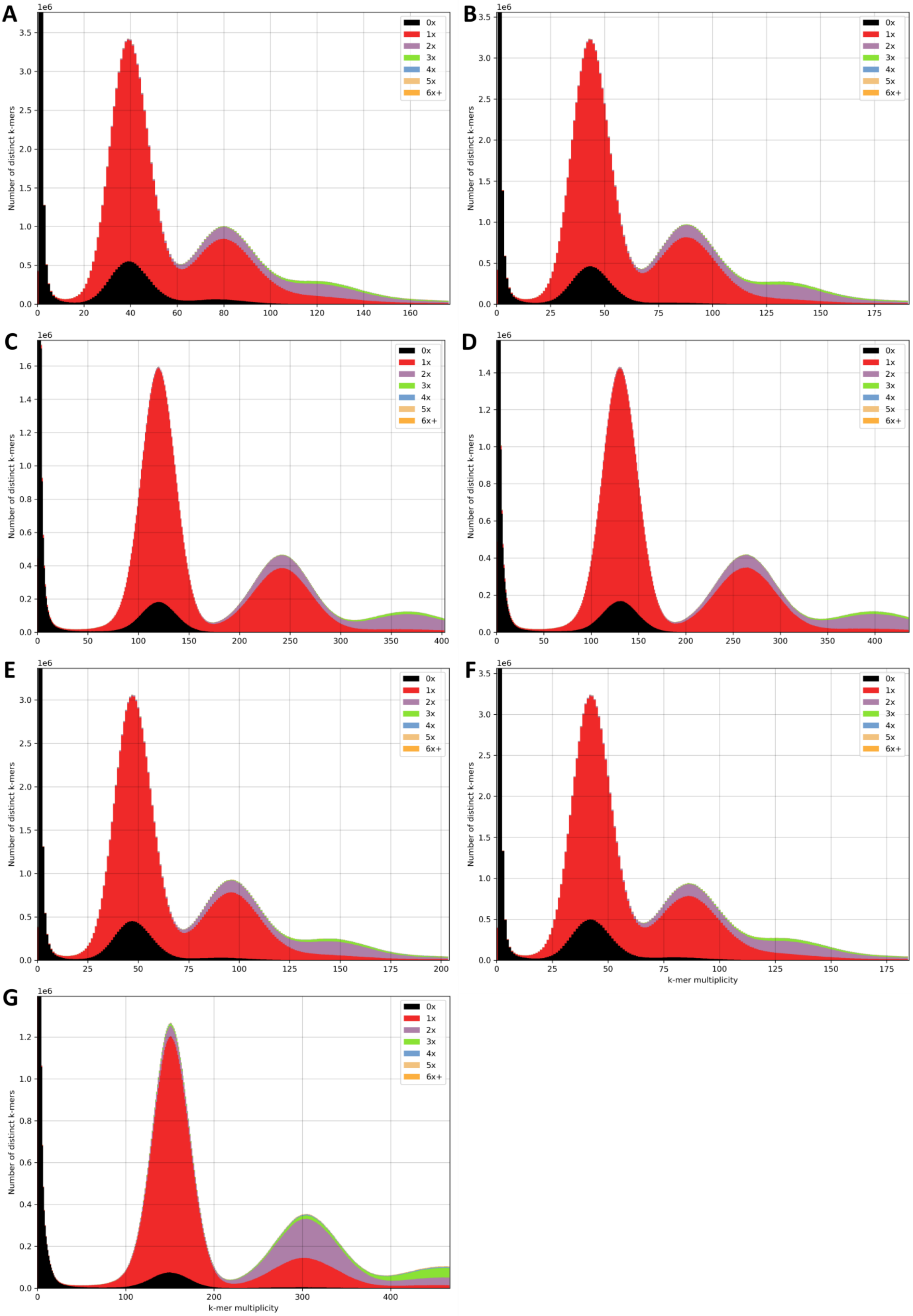
